# Modular Design of a Nedd8 FRET Sensor with a High Dynamic Range

**DOI:** 10.64898/2026.12.13.773682

**Authors:** Megan Finstrom, Min Kyung Park, Autumn Westinghouse, Sebastian O’Farrell, Isabella Veffredo, Owen Growney, Isabella Hofmann, Yun-Seok Choi

## Abstract

Genetically encoded fluorescence resonance energy transfer (FRET) sensors quantify protein targets in real time. However, converting target binding into a FRET change usually requires a large conformational change in the binder, and conventional FRET pairs have low dynamic ranges. Here we combine our modular design, in which two reporter domains flank the target-binding site and compete with target binding, with the chemogenetic pair ChemoG2 (eGFP and tetramethylrhodamine (TMR)-labelled HaloTag7). We built a sensor for free Nedd8, whose conjugation and deconjugation enzymes are anti-cancer drug targets. The sensor, eDEN1-ChemoG2^TMR^, has a dynamic range of 7.3, 23-fold higher than our previous mTurquoise2/mCitrine sensor. It binds free Nedd8 with a K_d_ of 493 nM and precursor Nedd8 18-fold more weakly (K_d_ = 8,878 nM). It reports deneddylation and its inhibition in real time. The design requires no conformational change in the binder, offering a potential route to high-dynamic-range FRET sensors for other targets.

## Introduction

Genetically encoded fluorescence resonance energy transfer (FRET) sensors are indispensable tools in cell and molecular biology research, enabling crucial real-time quantification of cellular target concentrations *in vitro* and in cells and facilitating efficient drug screening.^1-4^ The development of FRET sensors is technically challenging as conformational changes in the sensor upon binding to the target are necessary to produce a signal,^5-7^ and these sensors have an inherently low dynamic range.^8^

It remains difficult to de novo design a sensor that efficiently converts target binding into a change in FRET signal. Traditional sensor design relies on identifying or engineering a target-binding domain (the “binder”) that undergoes a large, target-induced conformational change.^5-7^ This conformational change is necessary to alter the distance or orientation between the FRET donor and acceptor fluorophores. However, binders that exhibit such a pronounced conformational shift are rare, limiting the range of targets for which effective FRET sensors can be developed. One approach for translation of a binding event to a FRET signal change is labeling the target with a fluorescent protein or dye. Rigorous validation is required to ensure that the attached fluorophore does not disrupt or alter the target’s native biological function^9,10^. Attaching a fluorophore to a target is also often impractical: chemical approaches require purified protein, and genetic fusion forces a choice between ectopic expression, which perturbs the pool being measured, and knock-in, which must be generated separately for each target and cell line. The modular biosensor design approach, developed by Davis et al., offers a solution by employing a domain that binds to the target (referred to here as the binder) and two reporter domains positioned on opposite sides of the target binding site.^11^ This design allows for target quantification based on competition between target binding and the interaction between reporter domains. By leveraging this competitive mechanism, we can achieve a change in FRET signal without need for the binder to undergo a considerable conformational shift.

The second limitation is the low dynamic range of traditional FRET pairs, such as the common cyan fluorescent protein/yellow fluorescent protein pair.^12,13^ A low dynamic range results in substantial measurement error, making the sensor unreliable, particularly in high-throughput drug screening applications where a robust signal-to-noise ratio is critical. Recently, new genetically encodable FRET systems, exemplified by the eGFP and HaloTag7 (HT7) pair (ChemoG) conjugated to tetramethylrhodamine (TMR), a fluorescent dye, have demonstrated an exceptionally high dynamic range.^14^

Here, we present a new FRET sensor design strategy that integrates our modular design principle for flexible signal conversion with the high-dynamic range ChemoG system. We applied this strategy to develop a sensor for Nedd8, a ubiquitin-like protein that regulates the activity of Cullin-RING E3 ubiquitin ligases. The Nedd8 conjugation cycle, particularly the enzymes involved in its transfer (neddylation) and removal (deneddylation), are prime targets for anti-cancer drug development.^15-18^ A reliable, high-performance Nedd8 FRET sensor is needed for monitoring the efficacy of Nedd8 inhibitors in both *in vitro* and cell-based assays.

As a proof-of-concept, we constructed a TMR-conjugated eDEN1-ChemoG2 sensor (eDEN1-ChemoG2^TMR^). This sensor overcomes the limitations of previous designs, exhibiting a dynamic range 23-fold higher than that of the existing Nedd8 FRET sensor we designed using a modular approach, which relies on the conventional mTurquoise2/mCitrine FRET pair.^11^ Furthermore, we demonstrate the utility of eDEN1-ChemoG2^TMR^ in real-time monitoring of deneddylation and its inhibition, laying the groundwork for the development of FRET sensors with significantly enhanced performance.

## Results

### Modular Design of FRET sensors with high signal dynamic range

To address the limitations in designing FRET sensors, we integrated our previously described modular design principle with a high-dynamic range FRET platform based on the eGFP donor and TMR-conjugated HaloTag7 (HT7^TMR^) acceptor pair. To validate this approach, we developed a sensor for Nedd8, a key regulator of ubiquitination and an essential target for evaluating the efficacy of inhibitors of Nedd8 enzymatic activity. For the binder, we utilized eDEN1, an engineered variant of the deneddylase DEN1 specifically designed to be catalytically inactive and highly selective for free Nedd8 (i.e., Nedd8 not conjugated to a substrate).^11^ We constructed the eDEN1-ChemoG sensor by inserting eDEN1 between the eGFP donor module and the HT7^TMR^ acceptor module (Fig. S1). eGFP and HT7^TMR^ were attached to opposite sides of the Nedd8 binding site on eDEN1. Thus, Nedd8 binding to the sensor should block the reporter domains from interacting, and the high FRET signal should only be detected in the absence of Nedd8 (Fig. 1).

**Fig 1.**
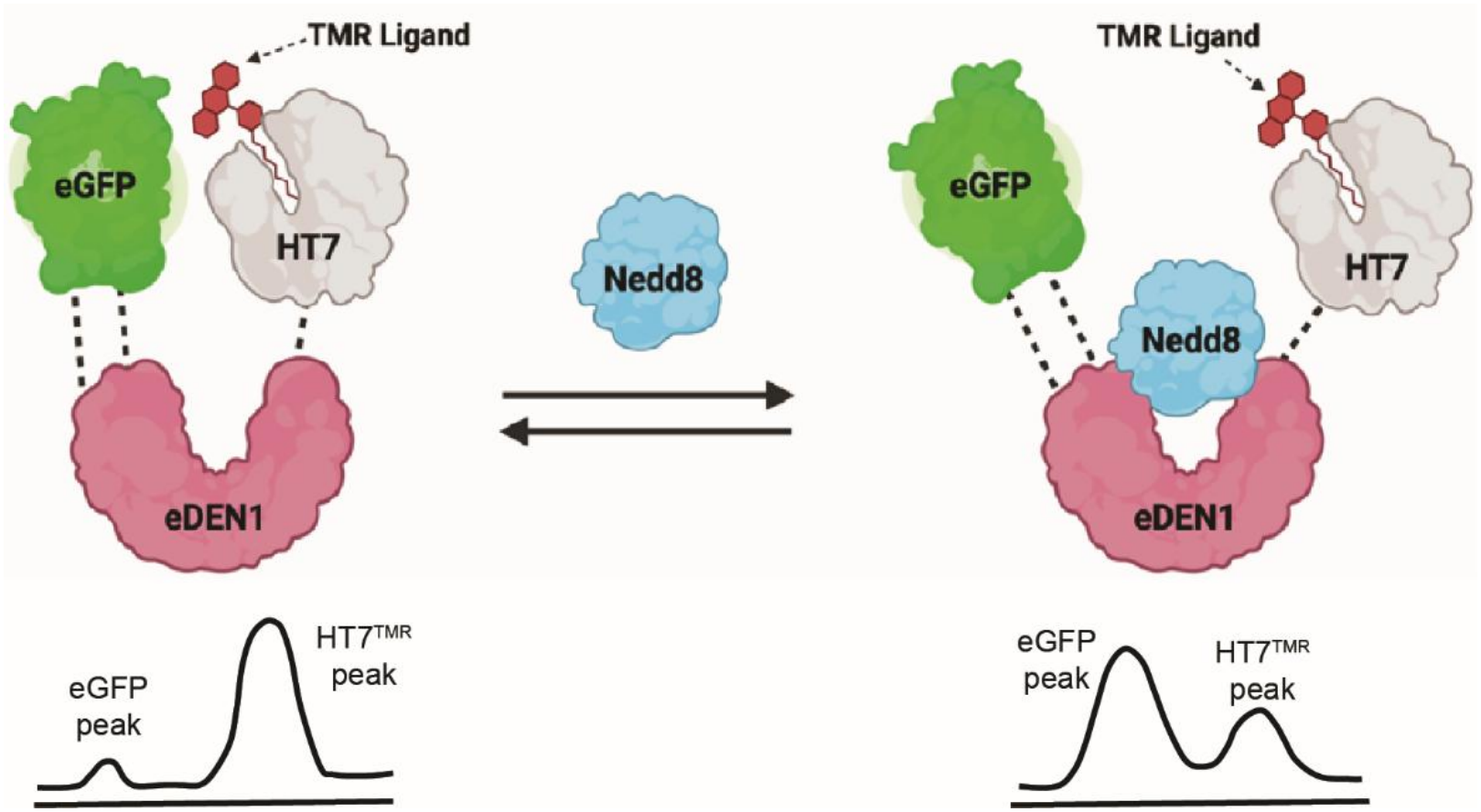
Design of eDEN1-ChemoG2^TMR^ and its FRET efficiency change upon Nedd8 binding. eDEN1-ChemoG2^TMR^ consists of the eDEN1 binder domain and the FRET reporter pair eGFP and HT7^TMR^. The dotted lines represent flexible linkers connecting domains. eGFP was inserted into a loop region of eDEN1 between P68 and A69, and HT7 was connected to the C-terminus of eDEN1. In the absence of Nedd8 (left), eGFP and HT7^TMR^ are close together, and FRET efficiency is high. Upon the binding of Nedd8 to eDEN1 (right), the eGFP and HT7^TMR^ domains are separated, decreasing FRET efficiency considerably. The emission spectra below the sensor schematics illustrate these changes: The HT7^TMR^ peak dominates in the absence of Nedd8, and the eGFP peak dominates in the low-FRET, Nedd8-bound state.

Recently, Hellweg et al. developed a series of ChemoG constructs (ChemoG1 to ChemoG5), in which increasing numbers correspond to additional mutations in eGFP and HT7 designed to improve FRET efficiency.^14^ Although ChemoG5 showed the highest FRET efficiency, we hypothesized that this increased efficiency is driven by very strong affinity between the eGFP and HT7 domains. In our competition-based FRET design, such high intermolecular affinity would not be optimal, as the robust interaction between the reporter domains could significantly hinder the binder’s ability to capture the target. Therefore, we selected ChemoG2, which has a high FRET efficiency (84.1%) and moderate inter-domain affinity. Notably, Hellweg et al. also selected ChemoG2 for several of their own biosensor applications, validating its practical utility.^14^ Hereafter, the TMR-labeled eDEN1-ChemoG2 construct is referred to as eDEN1-ChemoG2^TMR^.

### eDEN1-ChemoG2^TMR^ selectively binds to free Nedd8

We performed binding assays to simultaneously confirm the selectivity of eDEN1-ChemoG2^TMR^ for free Nedd8 and determine if the sensor achieved a high dynamic range. Nedd8-associated enzymes function by either conjugating free Nedd8 to target proteins or releasing conjugated Nedd8 back into its free form.^17^ Therefore, to accurately monitor the activity of these enzymes, it is essential that the sensor strictly discriminates free Nedd8 from its conjugated counterparts. To verify this capability, we evaluated the sensor’s selectivity against a conjugated form of Nedd8. As an example of conjugated Nedd8, we used precursor Nedd8, which has five additional amino acids at the Nedd8 C-terminus. Binding assays were performed with the sensor at a concentration of 100 nM eDEN1-ChemoG2^TMR^ over a range of concentrations of free Nedd8 (up to 12.8 μM) or precursor Nedd8 (up to 64 μM; Fig. 2A, B).

**Fig 2.**
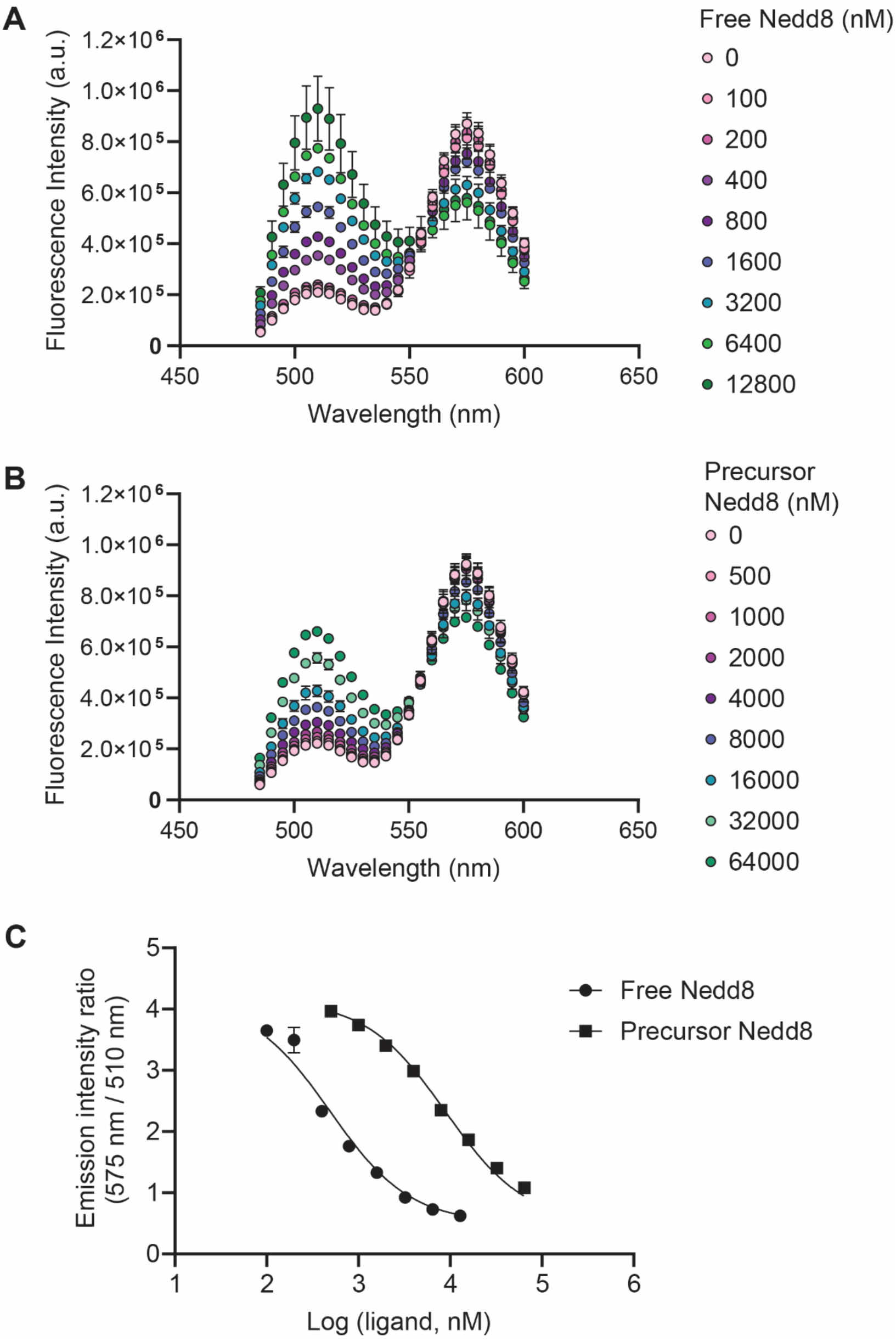
Signal from eDEN1-ChemoG2^TMR^ is correlated with Nedd8 concentration. Fluorescent intensity versus wavelength for 100 nM eDEN1-ChemoG2^TMR^ in the presence of a range of concentrations of (A) free Nedd8 or (B) precursor Nedd8. The excitation wavelength was 440 nm, and the emission spectra were recorded from 485 to 600 nm. (C) The emission peak intensity ratios (575 nm/510 nm) from the spectra in panels (A) and (B) were plotted against ligand concentrations. The data were fitted to a single-site binding model using GraphPad Prism software. K_d_, ^max^ΔR, and R_0_ were calculated from the fit. All assays were performed in triplicate, except for the highest concentration (64000 nM) of precursor Nedd8, which was measured in duplicate. The error bars represent the standard deviation.

The binding assay demonstrated that the sensor binds to free Nedd8 with a dissociation constant (K_d_) of 493 ± 24 nM (Fig. 2C). This affinity is comparable to the K_d_ of 324 nM reported for the previous sensor, eDEN1-FRET, which used the conventional mTurquoise2/mCitrine FRET pair.^11^ The similar binding affinities confirm that use of the ChemoG2^TMR^ system in our modular design did not interfere with the integrity of the Nedd8 binding site of eDEN1. The sensor showed significantly lower binding affinity for precursor Nedd8 (K_d_: 8878 ± 213 nM) than for free Nedd8 (Fig. 2C). The dynamic range was calculated as ^max^ΔR/R_0_, where ^max^ΔR is the maximum emission ratio change and R_0_ is the minimum emission ratio. The ^max^ΔR/R_0_ of the eDEN1-ChemoG2^TMR^ sensor was 7.28, 23-fold higher than that of eDEN1-FRET (^max^ΔR/R_0_ of 0.31).

### eDEN1-ChemoG2^TMR^ monitors deneddylation and inhibition of deneddylation in real-time assays

To evaluate the sensor’s performance in enzyme assays, we employed eDEN1-ChemoG2^TMR^ to monitor a deneddylation reaction in real time. Deneddylation is the enzymatic cleavage of conjugated Nedd8, which releases free Nedd8 from its substrate. The free Nedd8 generated during the reaction should bind to the eDEN1-ChemoG2^TMR^ sensor, inducing a decrease in the 575 nm/510 nm emission ratio. For this assay, we utilized DEN1 as the deneddylase and precursor Nedd8 as the substrate. DEN1 removes the five-residue C-terminal tail from precursor Nedd8 through the same chemistry it uses on Nedd8 conjugated to a natural substrate protein.^19,20^ Precursor Nedd8 was incubated with or without DEN1 in the presence of eDEN1-ChemoG2^TMR^. There was negligible signal change in the control reaction lacking DEN1, but in the presence of DEN1, the 575 nm/510 nm emission ratio changed in a manner that depended on the DEN1 concentration (Fig. 3A). To confirm that this signal reflected precursor Nedd8 cleavage, we analyzed the endpoint reaction products using SDS-PAGE (Figs. 3B and S3). In the presence of 6 nM DEN1, the precursor Nedd8 band was faint, and there was a prominent free Nedd8 band, indicating near-complete cleavage. In the presence of 1 nM DEN1, a distinct precursor Nedd8 band was detected, and the band corresponding to Nedd8 was faint. Together, these results show that eDEN1-ChemoG2^TMR^ reports deneddylation in real time and that the emission ratio change scales with enzyme concentration.

**Fig 3.**
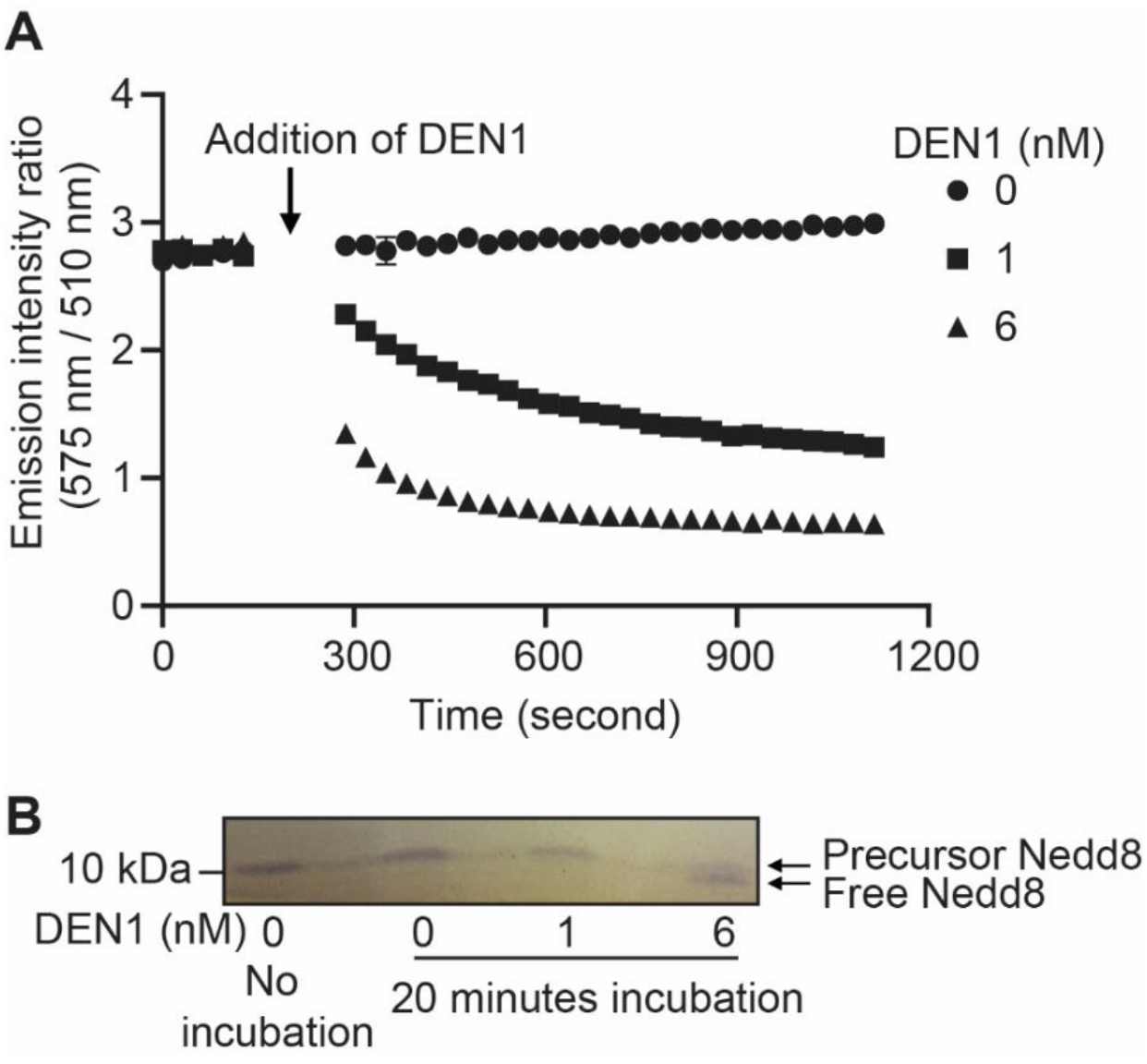
Deneddylation can be monitored in real-time using eDEN1-ChemoG2^TMR^. (A) Time-course of emission ratios of 50 nM eDEN1-ChemoG2^TMR^ during the cleavage of 2 μM precursor Nedd8 by DEN1 (0, 1, or 6 nM) at 23 °C. Fluorescence was recorded every 32 seconds, with DEN1 introduced at the 3-minute mark. The assay was performed in triplicate, and error bars represent the standard deviations. (B) Samples of reactions in the presence of no DEN1 or 1 or 6 nM DEN1 as shown in panel (A) analyzed using SDS-PAGE.

To test whether the sensor can monitor inhibition of Nedd8 enzyme activities, we used PR-619, a broad-spectrum inhibitor of deubiquitinases and deneddylases that inhibits DEN1 with an EC_50_ of approximately 20 µM.^21^ Because eDEN1 is an engineered variant of DEN1, we first tested whether PR-619 disrupts the sensing function of eDEN1-ChemoG2^TMR^. The 575 nm/510 nm emission ratio of the solution of 50 nM eDEN1-ChemoG2^TMR^ and 4 μM Nedd8 in the presence of 100 µM PR-619 was not significantly different from that in the presence of an equivalent volume of DMSO (Supplementary Fig. S2), indicating that PR-619 does not interfere with the sensing function of eDEN1-ChemoG2^TMR^. This is consistent with PR-619 acting at the catalytic cysteine of its target proteases^21^; eDEN1 lacks this residue. Next, we tested whether eDEN1-ChemoG2^TMR^ can report the inhibition of DEN1 by PR-619. The emission ratio of eDEN1-ChemoG2^TMR^ was significantly decreased in the presence of DEN1 alone, whereas the addition of 100 µM PR-619 prevented this change (Fig. 4). These results show that eDEN1-ChemoG2^TMR^ reports inhibition of deneddylase activity, making it well suited for screening of deneddylase inhibitors.

**Fig 4.**
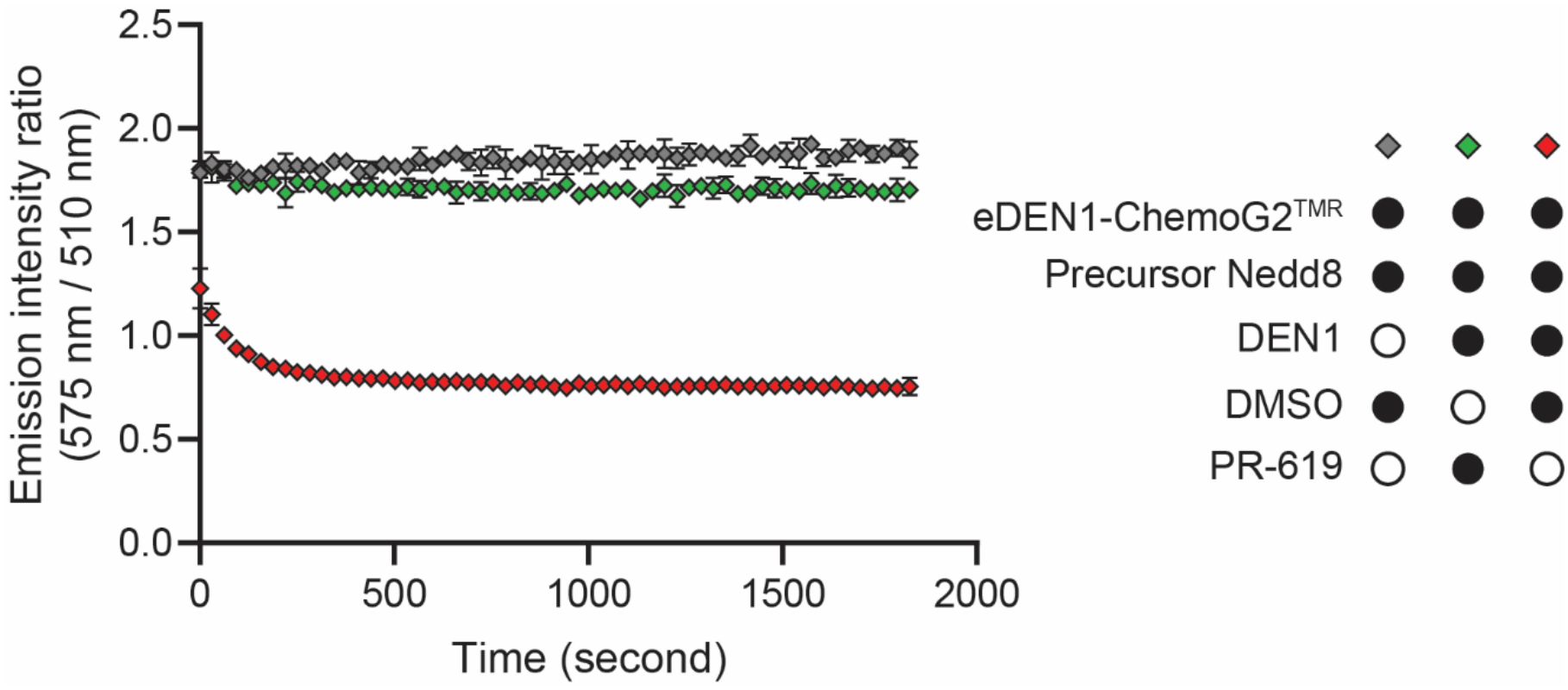
The eDEN1-ChemoG2^TMR^ sensor allows monitoring of inhibition of DEN1 by PR-619 in real time. DEN1 (6 nM) was preincubated with DMSO or 100 μM PR-619 for 40 minutes in the presence of 50 nM eDEN1-ChemoG2^TMR^ before adding 2 μM precursor Nedd8. Following the addition of precursor Nedd8 to the mixture, the emission ratio of eDEN1-ChemoG2^TMR^ was recorded every 31 seconds. The assay was performed in triplicate, and error bars represent the standard deviations.

## Discussion

Here we report design and validation of eDEN1-ChemoG2^TMR^, a FRET sensor that reports free Nedd8 with a dynamic range 23-fold higher than that of its fluorescent protein-based predecessor. FRET sensors have been extensively used to study target dynamics both *in vitro* and in cellular environments.^1,2^ However, the inherently low dynamic range of conventional FRET systems remains a significant hurdle.^8,13,14^ A low dynamic range can cause substantial measurement errors and limit the sensor’s reliability, particularly in high-throughput screening and real-time kinetic assays where high precision is necessary.^22^ To overcome this limitation, our FRET sensor design strategy integrates two recently established methodologies: a modular sensor design method and the high-dynamic range ChemoG platform.^11,14^ The modular architecture facilitates target-binding-induced signal changes without requiring significant conformational changes in the binder, and the ChemoG system dramatically enhances the overall signal dynamic range.

Despite significant advancements in oncology, effective therapeutics for many solid tumors remain elusive. Nedd8-associated enzymes have emerged as promising drug targets for these malignancies.^16,18,23^ Drugs that inhibit these enzymes alter the cellular pool of free Nedd8,^24^ and, therefore, the lack of methods that accurately measure free Nedd8 is a critical bottleneck in high-throughput drug discovery. The eDEN1-ChemoG2^TMR^ sensor addresses this need by providing a direct, real-time readout of inhibitor efficacy. Furthermore, because the sensor’s protein components are genetically encodable, eDEN1-ChemoG2^TMR^ can be used in cell-based drug screening, offering a distinct advantage over entirely synthetic probes.

A notable drawback of integrating the ChemoG system into our modular FRET design was the requirement for the labeling of the HT7 domain with a synthetic HaloTag ligand. This additional step increases assay costs and necessitates evaluating potential cytotoxicity in cell-based applications. However, both *in vitro* and in live cells, HaloTag technologies have proven to have excellent biocompatibility and reliability.^25,26^ Moreover, this labeling requirement ultimately confers significant experimental flexibility, allowing researchers to easily swap fluorophores to impart different spectral or chemical properties depending on the specific assay requirements.^14,27^

The modular design’s competitive mechanism requires that the N- and C-termini of the binder be positioned on opposite sides of the target-binding site. Naturally occurring binders frequently do not meet this topological requirement. Indeed, the native termini of eDEN1 are located in close spatial proximity. To circumvent this, we strategically inserted the eGFP module into a loop region positioned opposite the C-terminus.^28,29^ Moving forward, small antibody-like proteins (e.g., nanobodies or monobodies) whose termini naturally flank the target-binding site could serve as a highly effective, generalized platform for design of these modular FRET sensors.

Quantification of free Nedd8 has relied largely on immunoblotting, a slow and only semi-quantitative endpoint method.^24,30^ By reporting free Nedd8 continuously and distinguishing it from conjugated forms, eDEN1-ChemoG2^TMR^ makes this measurement practical for enzyme characterization and inhibitor screening in which the free Nedd8 pool itself is the readout. More broadly, the combination of modular sensor design with a high-dynamic range chemogenetic FRET pair is target-agnostic, and we expect the same strategy to yield sensors of comparable performance for other targets for which a suitable binder is available.

## Methods

### Plasmids

Free Nedd8 in pET3a and precursor Nedd8 in pET28a were gifts from Dr. Robert E. Cohen (Colorado State University at Fort Collins). eDEN1-ChemoG2 in a pET-6xHis/TEV vector (vector ID: VB240614-1591ybu) was purchased from VectorBuilder.

### Protein preparation

Both free and precursor Nedd8s were expressed in *E. coli* BL21-CodonPlus (DE3) cells following established procedures.^31^ After a 4-hour induction at 37 °C, cells were harvested and lysed. Because the expressed Nedd8 localized to inclusion bodies, the insoluble pellets were solubilized in PBS (pH 7.4) containing 8 M urea. The proteins were then refolded via dialysis with 50 mM Tris buffer (pH 7.5). Subsequent purification was carried out using tandem Q-Sepharose and SP-Sepharose ion-exchange columns (Cytiva), followed by a Superdex 75 size-exclusion column. eDEN1-ChemoG2 and DEN1 were expressed in the *E. coli* Rosetta strain at 7 °C for 72 hours and at 25 °C for 12 hours, respectively. Harvested cell pellets were resuspended in a lysis buffer consisting of PBS (pH 7.4), 350 mM NaCl, 10 mM imidazole, and 10 mM ß-mercaptoethanol. Following sonication, the lysate was clarified by centrifugation at 9,999 × g for 30 minutes at 6 °C. The soluble fraction was applied to a HisTrap FF column (Cytiva) pre-equilibrated with lysis buffer. Columns were washed, and then bound proteins were eluted using a linear gradient from 10 to 250 mM imidazole. The target fractions were pooled and further purified by size-exclusion chromatography on a Superdex 200 size-exclusion column (Cytiva) equilibrated in PBS (pH 7.4) supplemented with 1 mM DTT. All column chromatography was executed on an ÄKTA Pure system (Cytiva). Protein purity was confirmed by SDS-PAGE, and final concentrations were quantified via UV absorbance at 280 nm before the proteins were stored at -80 °C.

### Labeling HT7 ligand

To label eDEN1-ChemoG2 with TMR, a HaloTag ligand (Promega), eDEN1-ChemoG2 was reacted with TMR at a 1:2 molar ratio for 1 hour at 25 °C. The unreacted TMR was removed using Zeba spin desalting column 7K MWCO (Thermo Fisher). To calculate the concentration of the labeled sensor, samples collected before and after purification were analyzed via SDS-PAGE. A known quantity (2 µg) of unlabeled eDEN1-ChemoG2 was run alongside an equal volume of labeled eDEN1-ChemoG2^TMR^. ImageJ software was used to compare the gel band intensities, allowing determination of the concentration of the labeled sensor eDEN1-ChemoG2^TMR^ by comparing it to the unlabeled one.

### Binding assays

Binding assays were performed in PBS (pH 7.4) containing 0.05% Brij-35, 0.2 mg/mL bovine serum albumin, and 1 mM DTT. Assays were performed in triplicate, using 100 nM eDEN1-ChemoG2^TMR^. To calculate binding affinity (K_d_), assay data were fit to a single-site binding model in GraphPad Prism. eDEN1-ChemoG2^TMR^ was incubated with various concentrations of free or precursor Nedd8 in wells of a 96-well plate for 30 minutes to allow the binding reactions to reach equilibrium. The fluorescence spectra were then measured from 485 to 600 nm using a SpectraMax i3x microplate reader (Molecular Devices). The excitation wavelength was 440 nm.

### Deneddylation assay

Precursor Nedd8 (2 µM) and 50 nM eDEN1-ChemoG2^TMR^ in PBS (pH 7.4), 0.2 mg/mL bovine serum albumin, and 1 mM DTT were added to a 96-well plate and incubated in a SpectraMax i3x microplate reader (Molecular Devices) at 23 °C. Fluorescence intensities at 510 nm and 575 nm were measured every 32 seconds over the time course of the assay. The excitation wavelength was 440 nm. At 3 minutes, 0, 1, and 6 nM DEN1 was added to each solution, and the fluorescence intensities were monitored for 18 minutes. Each reaction was carried out in triplicate. After finishing the measurement, we immediately added SDS-PAGE sample buffers to the reaction solutions to terminate the reaction, and samples were analyzed on a 4-20% polyacrylamide gradient gel (Bio-Rad).

### DEN1 inhibition assay

The assay was performed in a reaction buffer consisting of PBS (pH 7.4), 0.2 mg/mL bovine serum albumin, and 1 mM DTT. To evaluate the inhibition of DEN1, the enzyme at 6 nM concentration was preincubated with either DMSO or 100 μM PR-619 for 40 minutes at 23 °C in the presence of 50 nM eDEN1-ChemoG2^TMR^ in a 96-well plate. Following the preincubation, the enzymatic reaction was initiated by the addition of 2 μM precursor Nedd8. Fluorescence intensities were continuously monitored every 31 seconds using a SpectraMax i3x microplate reader (Molecular Devices) at 23 °C. The samples were excited at 440 nm, and the fluorescence emission was measured at 510 nm and 575 nm to calculate the emission ratio.

### Statistics and Reproducibility

All binding, deneddylation, and inhibition assays were performed in triplicate (n = 3 independent reactions) except for the highest concentration (64000 nM) of precursor Nedd8, which was measured in duplicate, and the results are presented as the mean ± standard deviation. For binding assays, dissociation constants (K_d_) were determined by fitting the emission ratio (575 nm/510 nm) against ligand concentration to a single-site binding model in GraphPad Prism (version 10.1.0; GraphPad Software). The maximum emission ratio change (^max^ΔR), the minimum emission ratio (R_0_), and dynamic range (^max^ΔR/R_0_) were derived from the same fits. Error bars in all figures represent the standard deviation of three independent replicates. No data were excluded from the analyses, and no statistical method was used to predetermine sample size. The experiments were not randomized, and the investigators were not blinded, as the assays were quantitative plate-reader measurements with defined analyte concentrations.

## Data availability

The data supporting the findings of this study are available within the paper and its Supplementary Information. The source data underlying Figs. 2–4 and Supplementary Fig. S2 are provided as a Source Data file. The eDEN1-ChemoG2 expression plasmid and its full sequence are available from Addgene (#266413; https://www.addgene.org/266413/).

## Acknowledgements

M. F. performed portions of this research as a capstone project. Sanger sequencing of plasmids was carried out by Western SD Genetics & Genomics Core Facility at BHSU.

## Author contributions

Y.-S.C. conceived and supervised the study and designed the sensor. M.F. and M.K.P. designed and performed the protein expression, purification, and biochemical assays, analyzed the data, and prepared the figures. A.W., S.O., I.V., O.G., and I.H. contributed to protein preparation, labeling, and biochemical assays. Y.-S.C. wrote the manuscript with input from all authors. All authors read and approved the final manuscript.

