## Supplementary Figures S1, S2, and S3 for "Modular Design of a Nedd8 FRET Sensor with a High Dynamic Range"

MPSSHHHHHHSSGLVPRGSHMDPVVLSYMNSLLRQSDVSLLDPPSWLNDHIIGFAFEY
FANSQFHDCSDHVSFISPEVTQFIKCTSNPGGSGGMVSKGEELFTGVVPILVELDGDV
NGHKFSVSGEGEGDATYGKLTLKFICTTGKLPVPWPTLVTTLTYGVQCFSRYPDHMKQ
HDFFKSAMPEGYVQERTIFFKDDGNYKTRAEVKFEGDTLVNRIELKGIDFKEDGNILGH
KLEYNYNSHNVYIMADKQKNGIKVNFKIRHNIEDGSVQLADHYQQNTPIGDGPVLLPDN
HYLSTQSKLSKDPNEKRDHMVLLEFVTAAGITGGSGGAEIAMFLEPLDLPNKRVVFLAI
NDNSNQAAGGTRWSLLVYLQDKNSFFHYDSHSRSNSVHAKQVAEKLEAFLGRKGDKL
AFVEEKAPAQQNDYDAGMYVICNTEALCQNFFRQQTESLLQLLTPAYITKKRGEWKDLI
TTLAKTGIGTGFPFDPHYVEVLGERMHYVDVGPRDGTPVLFLHGNPTSSYVWRNIIPH
VAPTHRCIAPDLIGMGKSDKPDLGYFFDDHVRFMDAFIEALGLEEVVLVIHDWGSALGF
HWAKRNPERVKGIAFMEFIRPIPTWDEWPEFARETFQAFRTTDVGRKLIIDQNVFIEGTL
PMGVVRPLTEVEMDHYREPFLNPVDREPLWRFPNELPIAGEPANIVALVEEYMDWLHQ
SPVPKLLFWGTPGVLIPPAEAARLAKSLPNCKAVDIGPGENLLQEDNPDLIGSEIARWLS
TLEISG

**Fig. S1. Primary sequence of eDEN1-ChemoG2.** Grey, green, and red are the sequences of eDEN1, eGFP, and HT7, respectively.

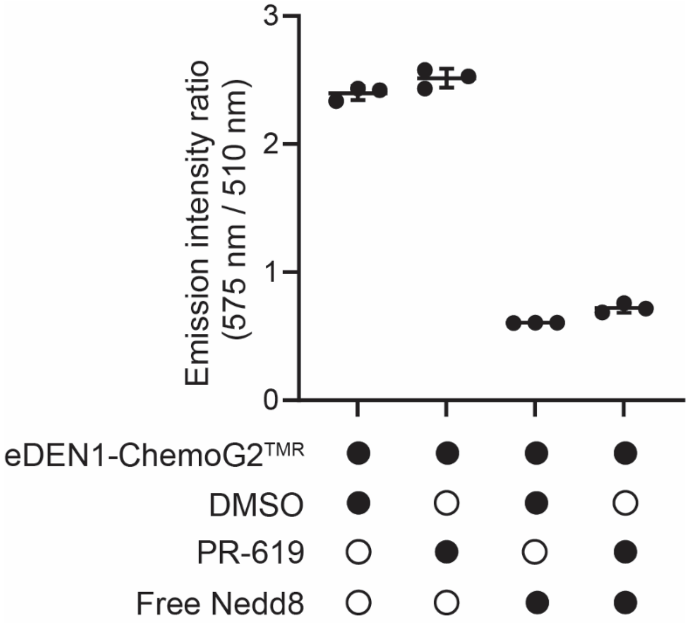


**Fig. S2. PR-619 has minimal effect on eDEN1-ChemoG2$^{TMR}$ function.** eDEN1-ChemoG2$^{TMR}$ (50 nM) was incubated with 100 µM PR-619 or DMSO for 40 minutes at 23 °C. Following this incubation, the mixtures were treated with 4 µM free Nedd8 or buffer for 20 minutes at 23 °C. Emission intensities were then measured at 510 nm and 575 nm using an excitation wavelength of 440 nm. Each reaction was performed in triplicate; bars represent the mean ± standard deviation.

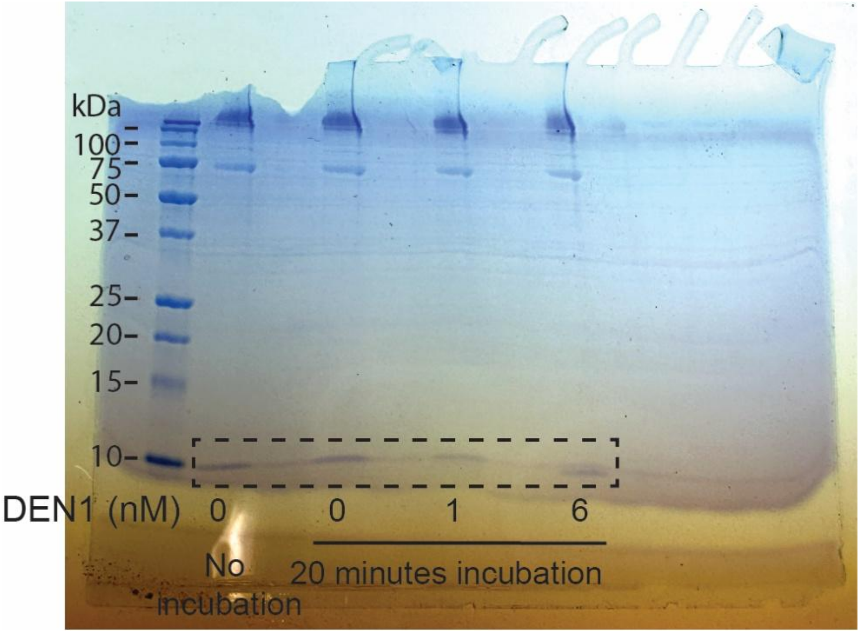


**Fig. S3. Uncropped SDS-PAGE gel image corresponding to Fig. 3B.** Endpoint reaction products from the deneddylation assay containing 2 µM precursor Nedd8 and 50 nM eDEN1-Chemo$G2^{TMR}$ incubated with 0, 1, or 6 nM DEN1 were resolved on a 4–20% gradient polyacrylamide gel and stained with Coomassie Brilliant Blue. Lane 1: molecular weight marker; Lane 2: 0 nM DEN1 (no incubation); Lane 3: 0 nM DEN1 (20 min incubation); Lane 4: 1 nM DEN1 (20 min incubation); Lane 5: 6 nM DEN1 (20 min incubation). The dashed box indicates the cropped region shown in Fig. 3B.
